# Parylene coating as a versatile strategy for biocompatible 3D printed microfluidics

**DOI:** 10.64898/2026.12.13.773692

**Authors:** Dries Janssen, Idris Salmon, Rochelle Aubry, Leticia De Oliveira Magalhães, Oswaldo Keith Okamoto, Adrian Ranga

## Abstract

Low cost and design flexibility have made 3D printing an emerging technology to fabricate microfluidic chips for biological applications. Despite its potential, widespread adoption of this technology remains limited due to poor resin biocompatibility for cell and organoid culture. Here, we show that Parylene coating is a quick and efficient approach to render 3D printed microfluidic chips biocompatible. To assess resin biocompatibility quickly and accurately, we developed a biocompatibility assessment pipeline for 3D tissue combining morphological analysis and flow cytometry-based live/dead assays to evaluate on-chip cell viability and tissue size. Using this pipeline, we evaluated various resins and washing cycles for organoid culture, and demonstrated differences in biocompatibility between matrices and processing protocols. To improve the biocompatibility of 3D printable materials, we evaluated Parylene coating as a diffusion barrier to reduce material toxicity. Parylene coated devices yielded cell viability and organoid growth comparable to polystyrene controls across four commercially available resins. In contrast to more commonly used extraction protocols, which show high resin to resin variability, Parylene coating can serve as a more versatile technique to render photopolymerizable resins biocompatible. Applying the biocompatibility assays developed here in conjunction with Parylene coating could pave the way for more widespread use of 3D printed devices in organoid and organoid-on-chip applications.

## Introduction

Microfluidic devices for organ-on-chip applications are promising systems for in vitro studies of organ-level physiology, as they allow spatially defined interactions between different cell types and perfusion, which cannot be reproduced in conventional cell culture systems (Bhatia & Ingber, 2014). Current microfluidic fabrication is dominated by poly(dimethylsiloxane) (PDMS) based fabrication. Although PDMS offers good biocompatibility, the technique has several key limitations. Indeed, PDMS manufacturing provides relatively low design flexibility, is poorly scalable and is difficult to adapt to process automation due to the labour intensive nature of PDMS photomask generation, casting, bonding, and assembly. Additionally, the known absorption of small molecules in PDMS devices may interfere with cell differentiation protocols using these molecules and limit their use in drug screening assays (van Meer et al., 2017; Berthier et al., 2012; Nianzhen Li et al., 2009).

Due to these limitations, techniques such as 3D printing have been explored as an alternative to PDMS-based fabrication of microfluidic chips (Macdonald et al., 2017). In contrast to PDMS based fabrication, 3D printing offers greater design flexibility, simplifies chip assembly, and does not require the fabrication of expensive molds for PDMS casting, which often requires access to expensive cleanroom facilities. Importantly, 3D printing has emerged as a promising alternative for microfluidic device fabrication due to the relatively recent possibility to print at resolutions into the micrometer range even with inexpensive consumer-grade instruments. Therefore, this technology allows for rapid prototyping and easier process automation, making microfluidics more broadly available (Bhattacharjee et al., 2016). For biological applications, an additional advantage is that 3D printed resins exhibit lower absorption of small molecules, making them a more attractive material for drug screening studies or models that require small molecule based differentiations (Amoyav et al., 2021; Nianzhen Li et al., 2009; van Meer et al., 2017, van Meer et al., 2017,). Recent studies have demonstrated the potential of 3D printed microfluidics in multiple biological applications. For example, 3D printed chips have been used to differentiate mesenchymal stem cells for drug screening (Riester et al., 2022), to create oxygen gradients to test the effect of hypoxia on cancer progression (Zhang et al., 2026) and for organoid vascularization, where endothelial cells and pericytes were used to vascularize neural organoids (Salmon et al., 2022).

Although there are clear advantages to 3D printed microfluidics, varying resin biocompatibility due to leachates of toxic molecules such as photoinitiators and unpolymerized monomers remains the primary constraint for wider implementation of these systems (Bhattacharjee et al., 2016; Delannoy et al., 2025; Jönsson et al., 2025; Guttridge et al., 2022). While numerous 3D printable resins are available from different manufacturers, the composition of these resins is often not fully disclosed, which makes initial biocompatibility assessment difficult. Recently, some resins have been ISO 10993-3 and ISO-10993-5 certified, suggesting that these materials are non-mutagenic and are not cytotoxic, enabling their use in dental and surgical guide applications. However, since these certifications are based on testing on immortalized rodent cell lines such as L929, limited exposure time, and relatively lax thresholds (eg. pass at 70% cell viability), the compatibility of these resins with human stem cell derived in vitro systems such as organoids is unknown. To increase biocompatibility, various extraction protocols have been developed to leach out toxic components from the 3D printed materials in contact with cells. In these extraction protocols 3D printed materials have been incubated in water, isopropanol (IPA), or ethanol to dissolve toxic compounds. Although extraction steps significantly reduce cell toxicity, every study reports a customized extraction protocol tailored to the experimental setup and resin. For example, in cancer studies, skin, prostate, lung or pancreas cancer cells were successfully cultured on 3D printed microfluidics after a short 5 minutes ethanol extraction (Steinberg et al., 2023), breast cancer cells required a 2 hour ethanol extraction step (Ye Ong, et al., 2025), while for kidney and intestinal cancer lines ethanol extraction steps of 24 hours were used (Zhang et al., 2026). For non-cancerous cells, C2C12 myoblast and L929 fibroblast cells (Brooks & Yadavalli, 2024), overnight IPA washes were needed to render 3D prints biocompatible, although different resins showed different levels of biocompatibility after treatment. For vascularized neural organoids, IPA washes of 6 days were reported (Salmon et al., 2022). The use of wet autoclave post processing where samples are autoclaved while submerged in water has also been reported as a potential leachate extraction method for 3D printed devices; while this technique reported significant reduction in toxic molecule diffusion into the cell media, differences in leachates after the treatment were nonetheless observed between resins (Jönsson et al., 2025).

Overall, the shorter extraction steps used in cancer studies, in contrast to longer ones used for stem cells and organoids (Kamata et al., 2020; Kim et al., 2022; Steinberg et al., 2023; Salmon et al., 2022) suggests there may be differences in the capability of biological systems to handle levels of material toxicity. Equally, differences in resin chemistry and in polymerised resin microstructure may be underlying reasons for different extraction steps for each resin (Bouchema et al., 2026, Rogers et al., 2021, Zhu et al., 2015). Since troubleshooting extraction protocols for each system is time consuming and impractical, a more universal post-processing approach that consistently renders different materials biocompatible would be advantageous. An alternative approach to extraction is to prevent the leaching out of toxic compounds by coating the material with a chemically inert barrier. One of these approaches is Parylene c coating, a technique widely used to enhance the biocompatibility of neural and cardiovascular implants (Golda-Cepa et al., 2020; Musgrove et al., 2023). Emerging evidence suggests that Parylene c coating can improve the biocompatibility of 3D printed materials, although only a small number of studies have been performed thus far. Most of these studies evaluate cell viability but do not quantify cell or organoid growth, a key indicator of cytotoxicity, which is particularly important for organoids and 3D tissues (O’Grady et al., 2021; Musgrove et al., 2023).

In this study, we tackle the biocompatibility bottleneck of 3D printed microfluidics. We show that when assessing biocompatibility, tissue growth is an essential and more sensitive metric than cell viability. We therefore introduce a biocompatibility assessment pipeline in which both cell viability, through flow cytometry, and organoid growth are taken into account to obtain a more complete view of material biocompatibility. We tested this pipeline to assess the efficiency of two resin toxin extraction protocols on four commercially available resins. Additionally, we explored how Parylene c coating can enhance the biocompatibility of 3D printed resins. Finally, we validated the use of Parylene coating on more complex microfluidic chips designed for organoid vascularization and assessed the attachment of endothelial cells and pericytes to the microfluidic channel, as well as tissue fate acquisition and maintenance of both tissues.

## Results

Cytotoxicity of 3D printed resins varies depending on cell type and resin composition. Pluripotent stem cells and organoids derived from such cells are particularly sensitive to these materials. As such, in this study, we used human pluripotent stem cell-derived (hPSC) neural organoids as a biological testbed for assessing resin biocompatibility. To assess the long term toxicity of 3D printed materials on neural organoids, we developed a pipeline in which neural organoids were cultured for 14 days with 8 days of culture on 3D printed disks (**Fig. 1a**). After 14 days, the tissue was imaged, and an initial morphological assessment of organoid survival was performed. Secondly, we measured the organoid diameter to quantify organoid growth. Finally, the organoids were dissociated to obtain a single cell suspension, and cell viability was quantified using live/dead staining combined with flow cytometry. Current state of the art commercially available biocompatible 3D printed materials have been developed for surgical and dental applications To assess whether these resins meet the standards for organoid applications, we cultured organoids on 3D printed disks made of Dental SG and Surgical Guide resins, which were either cured or left uncured, and compared to control organoids cultured on polystyrene. After qualitative morphological analysis of organoid viability (**Fig. 1b**), we found that the majority of dead organoids were on the uncured material, although differences among resins were observed. Curing the material reduced organoid mortality for Dental SG, while no improvement was observed for Surgical Guide (**Fig. 1c**). Alongside this qualitative assessment of organoid survival, we developed additional quantitative metrics to provide a more complete view of material toxicity. At the assay endpoint (day 14) organoid growth was quantified by measuring live imaged organoid diameter and cell viability was evaluated by flow cytometry using calcein AM and ethidium homodimer dye staining of dissociated cells. For both resins, these quantitative metrics confirmed previously observed differences between resins: for Dental SG, both cell survival and organoid diameter were significantly lower on uncured material (**Fig. 1d**), while for Surgical Guide, curing did not have an important effect (**Fig. 1e**). In all cases and by all metrics, organoids grown on 3D printed material were found to be less healthy than controls, suggesting that these 3D printed materials are not appropriate for direct use in organoid applications.

**Figure 1.**
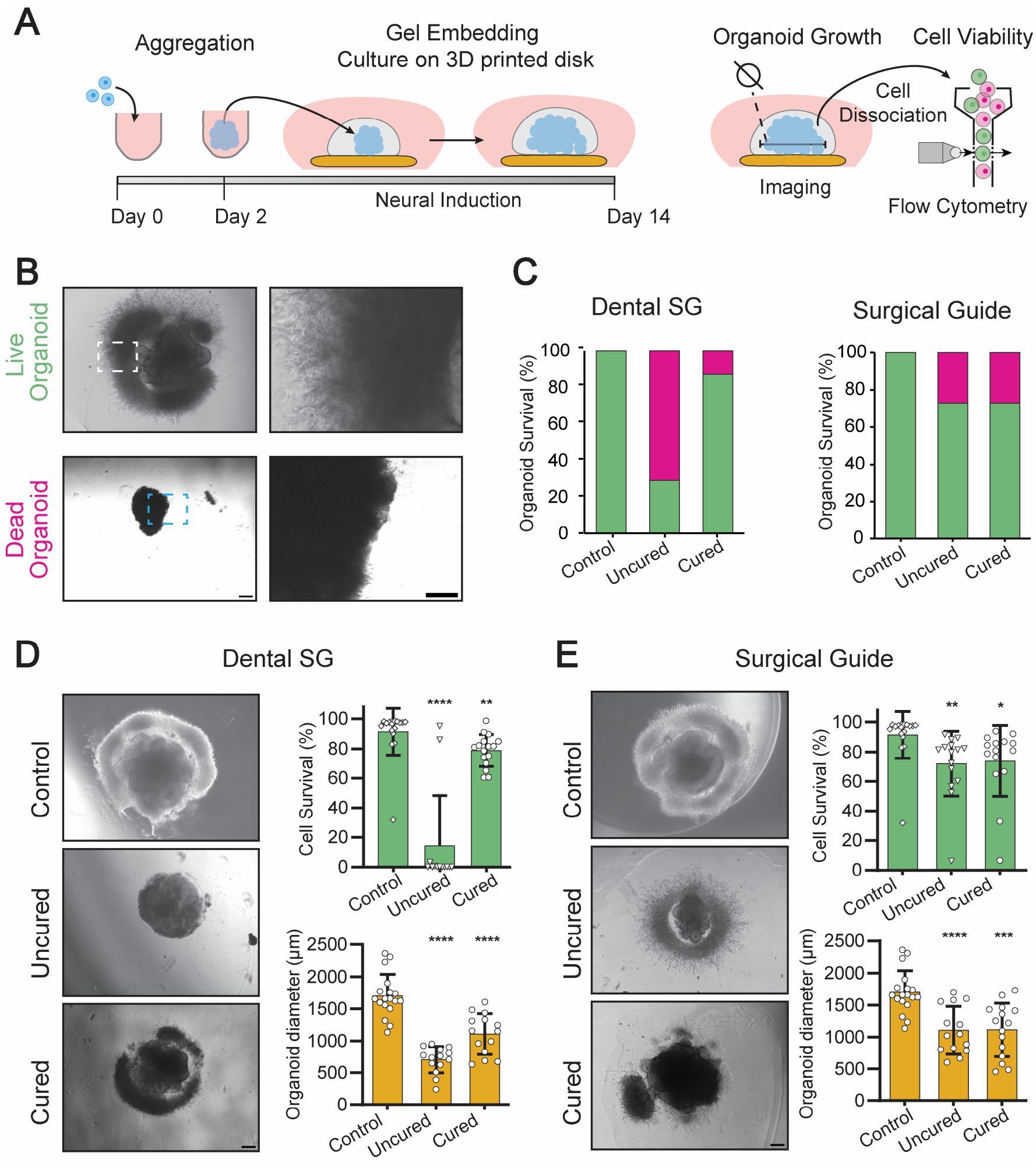
3D printed material cytotoxicity screening pipeline. (a) Timeline of cytotoxicity screening workflow, starting with stem cell aggregation (Day 0) followed by neural induction (Day 2-6), organoid embedding on a 13 mm diameter, 3D printed disk (Day 6) followed by culture on 3D printed disk (Day 6-14) followed by assessment of cell viability and organoid growth (Day 14). (b) Representative image of a live and a dead organoid at Day 14. (c) Organoid survival following culture on uncured or unwashed 3D printed disks with polystyrene as the control. (d-e) Single cell live dead assay and organoid diameter. Each data point corresponds to one organoid from n=3 biological replicate experiments, scale bars: 100 µm, full organoid, 200 µm zoom in for (b), n=3 biological replicate experiments, scale bars: 200 µm for (d-e).

To assess whether resin washing steps could improve biocompatibility, two extraction protocols were developed. The short wash protocol consisted a 24 hour IPA wash followed by a 24 hour milliQ water (MQ) wash, while the long wash protocol was designed to maximise passive diffusion by boiling the material in MQ for 1 hour, followed by a 24 hour IPA wash and a 6 day MQ wash (**Fig. 2a**). We tested these protocols on four 3D printing resins, Dental SG and GR-10 which both have biocompatibility levels compliant with ISO 10993-3 and ISO 10993-5, Denta Guide which is a class I biocompatible material requiring cytotoxicity certification and ABS, which has no biocompatibility certification, in order to assess whether extraction protocols could render resins not designed for cell culture applications biocompatible. The organoid assay developed previously was used to assess organoid size and cell viability (**Fig. 2b-e**). ABS, GR-10, and Denta Guide all showed cell viability values similar to or higher than the control for all the washing protocols. Notably, Dental SG remained an outlier under both wash protocols, with significantly lower cell viability than the control. For organoid diameter, variable results were observed among the four resins. For the short wash protocol, no resins had organoid sizes similar to the control, whereas for the long wash, only GR-10 Guide and Denta Guide had diameters similar to the control. Although cell viability was similar to the control across both wash protocols for most resins, the organoid diameter gave a different view, indicating high variability among resins and between protocols (**Fig. 2b-e**). These results underscore that approaches based on washing alone cannot reliably overcome resin-specific differences in leachable toxicity and thus require the optimization of an extraction protocol for each individual resin. This highlights the need for a more broadly applicable technique to improve resin biocompatibility.

**Figure 2.**
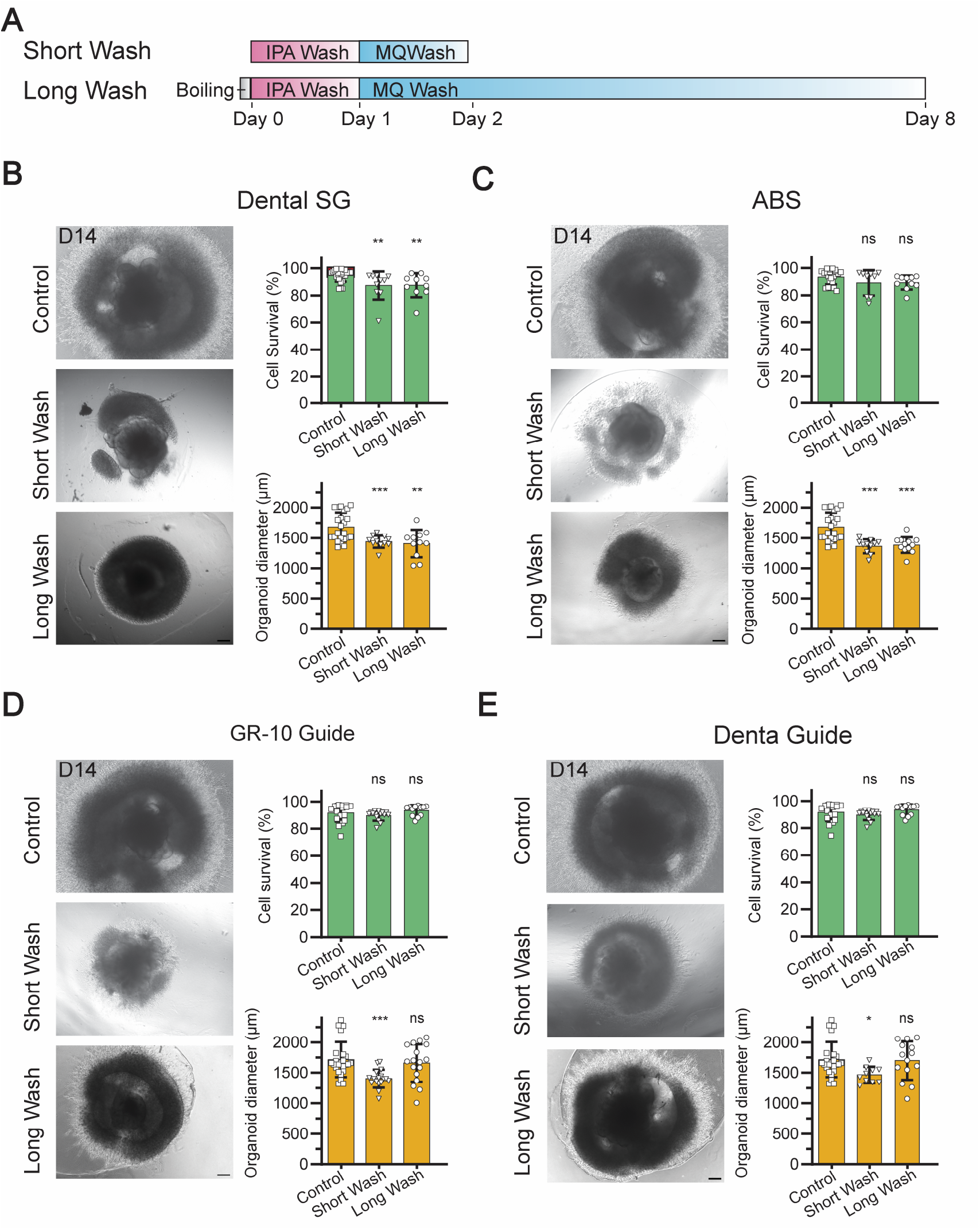
Material toxicity screening using short and long toxin extraction protocols. (a) Timeline of the short and long wash protocol. (b-e) Percentage of live cells and organoid diameter for organoids cultured on 3D printed disks subjected to the short and long extraction protocol, with polystyrene as the control. (b) Dental SG, (c) ABS, (d) Pro3dure GR-10 Guide, (e) Denta guide. Representative images at Day 14 are shown for each condition. Each data point corresponds to one organoid from n=3 biological replicate experiments. Scale bar: 200 µm for (c-d).

To evaluate whether Parylene coating could improve the biocompatibility of 3D printed materials, 3D prints after the short wash protocol were coated with Parylene (**Fig. 3a**). To validate whether Parylene coating remained stable on 3D printed material over long durations, we performed contact angle measurements immediately after, at 7 and 30 days after coating. These measurements showed a stable contact angle over 30 days, indicating maintenance of Parylene coating integrity for at least 30 days (**Fig. 3b**). To assess the effectiveness of Parylene coating to improve biocompatibility, 3D printed disks using the same four resins were coated with Parylene and biocompatibility was assessed (**Fig. 3c**). For all four Parylene coated materials, organoids had similar cell survival as in polystyrene control conditions (**Fig. 3d**). Additionally, organoids had a similar diameter compared to the control for all resins, indicating similar biocompatibility of Parylene coated devices compared to the control (**Fig. 3e**). To compare both the short and long wash protocols with the Parylene coating, we calculated the distance from the average control condition for each resin. Additionally, we tested whether statistical differences were present between the four different resins for each post-processing protocol (**Fig. 3f,g**). For the short wash protocol, the different resins responded similarly for both cell viability and organoid diameter. Both variables were farthest from the control among all the tested post-processing protocols, indicating consistently low biocompatibility (p-value, cell survival: 0.696, organoid diameter: 0.281). The long wash protocol showed the largest differences among resins, although variability was largest for organoid diameter, indicating high resin dependence on the outcome (p-value, cell survival: 0.082, organoid diameter: <0.01). For Parylene coating, the lowest inter resin variability was observed, indicating high consistency in biocompatibility across different resins (p-value, cell survival: 0.982, organoid diameter: 0.918) (**Fig. 3f,g**).

**Figure 3.**
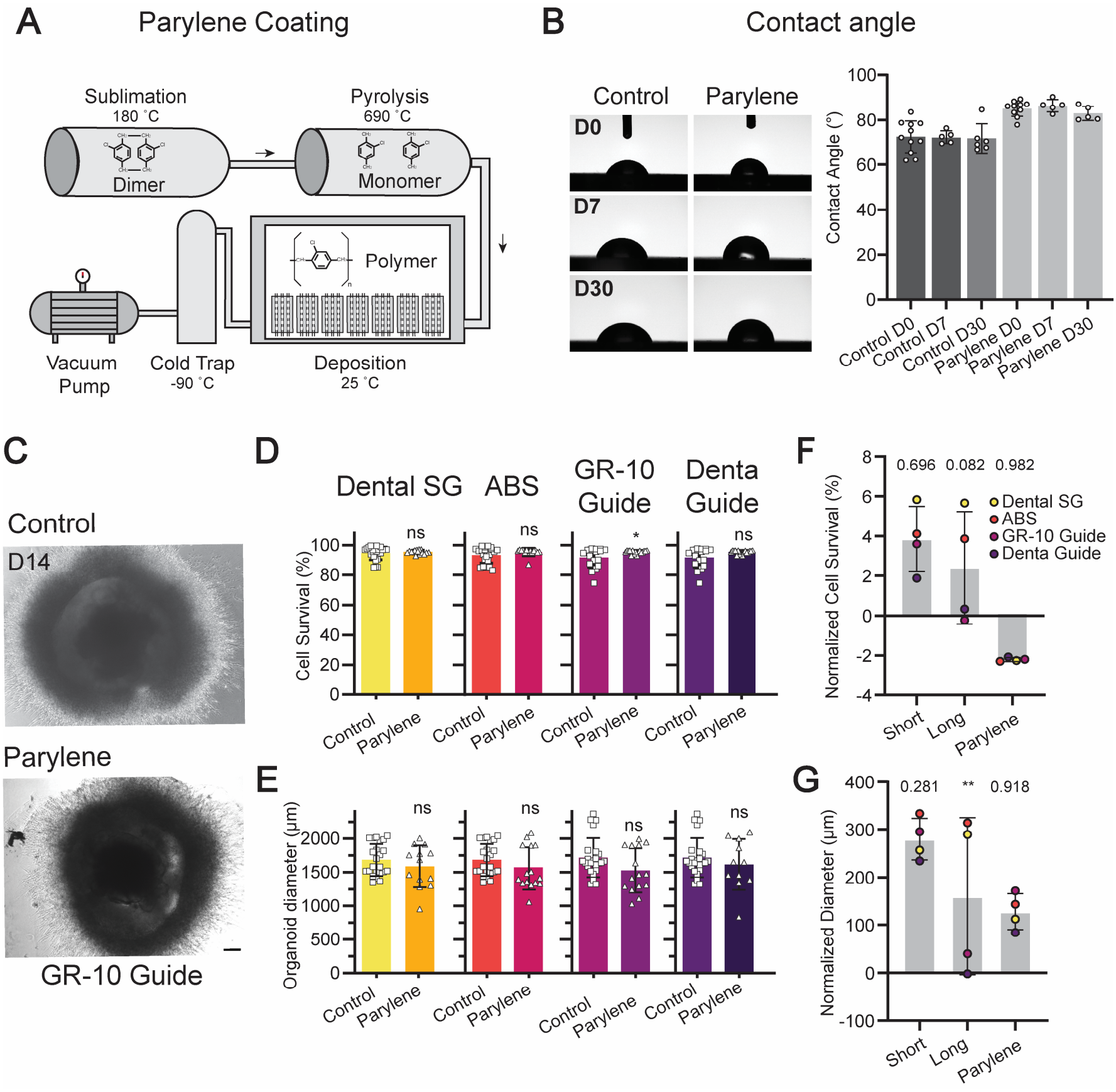
Material toxicity screening of parylene coated 3D printed materials. (a) Schematic illustration of the parylene coating process, starting with sublimation of the parylene c dimer, and following with pyrolysis to generate monomers, which creates a parylene c deposition on the chips and disks in the deposition chamber. (b) Contact angle measurement of parylene coated and non coated 3D printed material at 0, 7 and 30 days after coating. (c) Representative image of a day 14 neural organoid cultured on polystyrene and on a parylene coated GR-10 disk. (d) Cell survival and (e) organoid diameter of organoids cultured on parylene coated 3D printed disks with polystyrene as a control. (f) Cell survival and (g) organoid diameter normalized to the average polystyrene control for the short wash protocol, the long wash protocol and parylene coated materials. Each data point represents the average normalized cell survival or organoid diameter for one resin. Differences in cell survival and organoid diameter for each post processing protocol between different resins were assessed with a Brown-Forsythe one way ANOVA with a Welch correction. Scale bar: 200 µm for (c), Data from n=3 biological replicate experiments (d-g).

To assess whether Parylene coating was also effective in complex microfluidic designs, we developed two new microfluidic devices. The first design was designed to maximize throughput and consisted of 18 organoid chambers per chip, with 4 chips per standard well plate format, for a total of up to 72 organoids per plate (**Fig. 4a**). To validate whether Parylene coating altered vascular cell attachment, we differentiated pluripotent stem cells towards the vascular lineage. Upon differentiation, these cells were dyed with CMFDA dye and seeded on control polystyrene plates coated with Matrigel only, on polystyrene plates treated with Parylene followed by Matrigel coating and on Parylene treated 3D printed material coated with Matrigel (**Fig. 4b**). Cell coverage area was assessed 24 hours after cell seeding by binarizing fluorescence images (**Fig. 4c**). Parylene coated polystyrene and parylene coated 3D printed material both showed similar cell attachment compared to the control (**Fig. 4d**). Additionally, we tested which ECM coating was most efficient for the attachment of endothelial cells and pericytes. Parylene treated microfluidic channels were coated with 1% Matrigel, 5 μg/mL fibronectin, or 0.2% gelatin, and the area of attached cells was quantified 24 hour after seeding (**Fig. 4e,f**). 1% Matrigel showed the highest cell coverage area 24 hours after seeding, comparable to the polystyrene control. In contrast, gelatin showed the lowest coverage area, with results comparable to the uncoated chip control, followed by fibronectin, which showed intermediate attachment but exhibited high variability (**Fig. 4e,f**).

**Figure 4.**
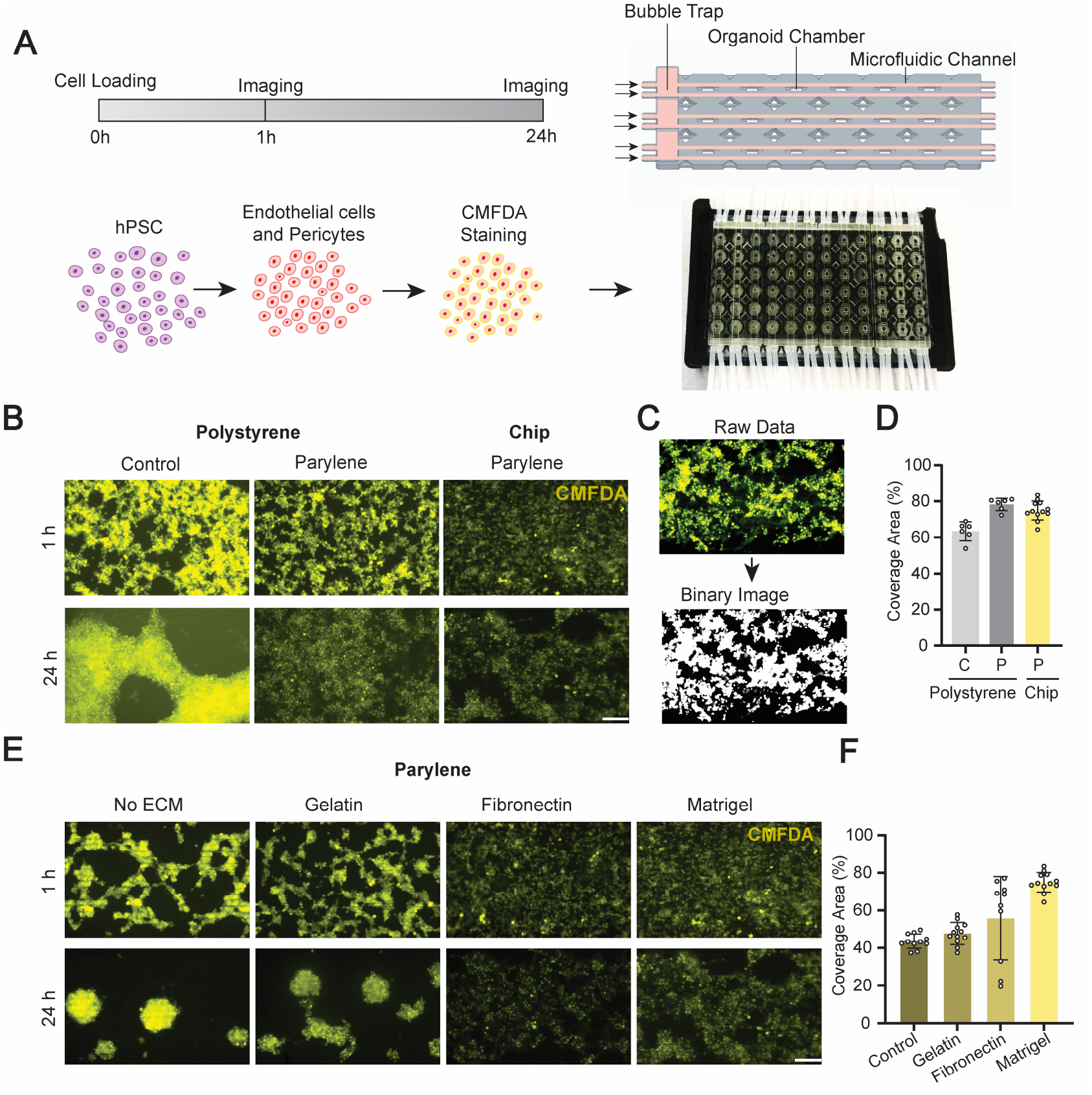
Cell attachment assay for parylene coated 3D printed material. (a) Timeline of cell attachment assays on a newly developed high throughput microfluidic chip design containing 18 organoid chambers per chip, with 4 chips integrated into a bottomless 96 well plate. (b) Representative images of fluorescently labeled endothelial cells and pericytes seeded on polystyrene coated with Matrigel, parylene coated polystyrene coated with Matrigel, and parylene coated 3D printed material coated with Matrigel, 1 hour and 24 hour after cell seeding. (c) Representative example of coverage area calculation. (d) Cell coverage on parylene and uncoated coated materials, 24 hour after seeding. (e) Representative images of parylene coated 3D printed material coated with different ECM coatings: no ECM, gelatin, fibronectin and Matrigel, 1 hour and 24 hour after cell seeding and (f) the cell coverage area of cells fluorescently labeled endothelial cells and pericytes for each condition. Data from one biological experiment (d, f) and scale bar: 100 µm (b,e).

A second microfluidic device was designed to maximize ease of implementation by reducing handling and assembly complexity and allowing long-term culture of organoids and additional support cells (**Fig. 5a,b**). Compared to the first design, it replaced external media reservoirs with built-in reservoirs. Additionally loading ports were designed to allow for easy loading of media, ECM, or cells into the microfluidic channels (**Fig. 5b**). To validate whether Parylene coated chips successfully vascularize neural organoid while maintaining proper differentiation profiles stem cell-derived endothelial cells and pericytes were seeded in the microfluidic channels, using the loading ports and human pluripotent stem cell-derived neural organoids were embedded in the central organoid chamber (**Fig. 5a,b**). Successful vascular sprouting was observed on day 8 of culture, 2 days after on-chip seeding. At day 18 more than 90% of the organoid chamber was covered by vascular networks (**Fig. 5a,b**). Additionally, both the neural organoid and the vascular cells were kept in culture for up to 30 days. Both fate maintenance and vascularization were shown through immunohistochemistry of CD31 (endothelial cells), PDGFRβ (pericytes) and MAP2 (neurons) at 30 days (**Fig. 5d**) in culture.

**Figure 5.**
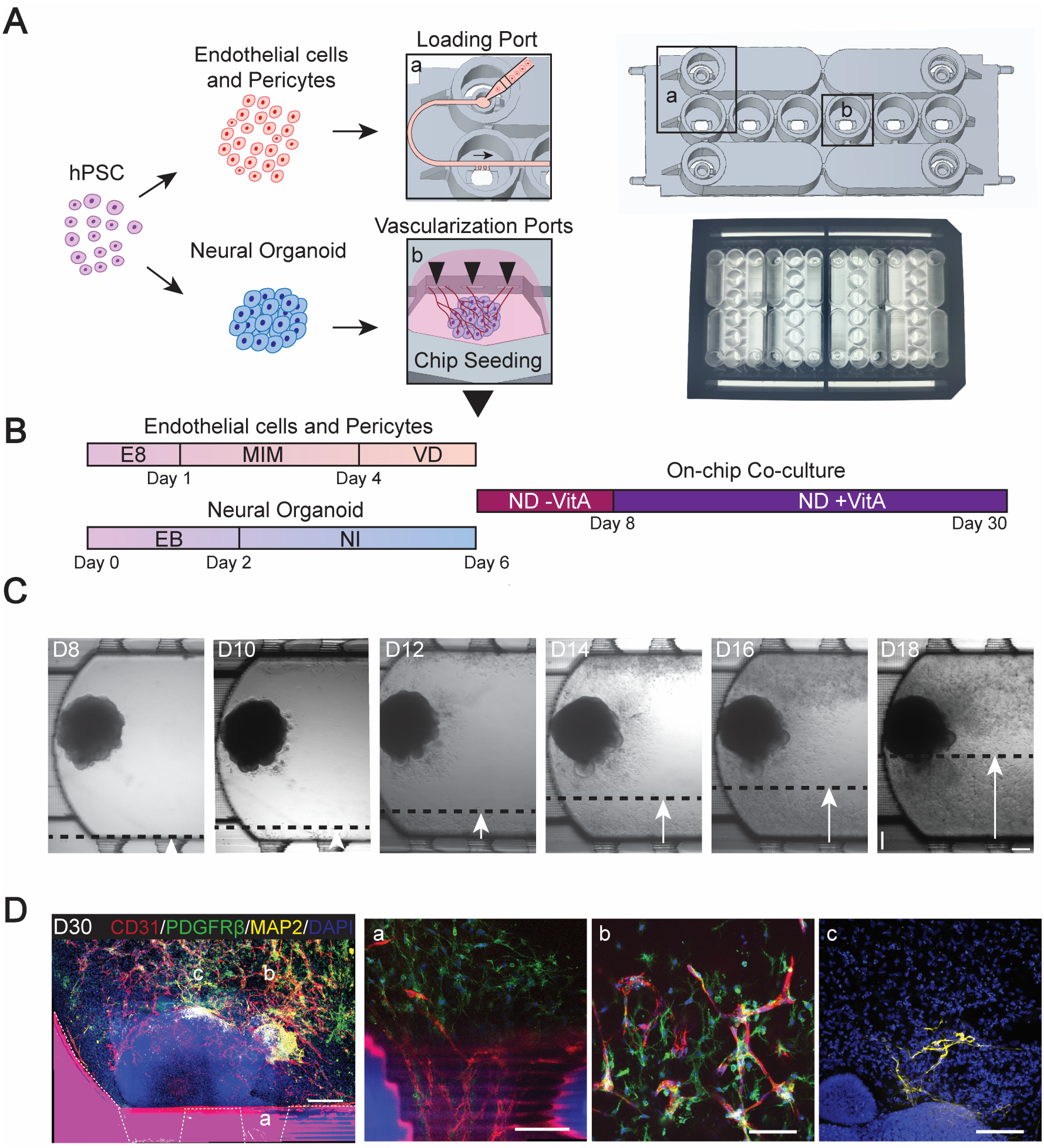
Co-culture of neural organoids, endothelial cells and pericytes on a parylene coated multiplexed 3D printed microfluidic chip. (a) Illustration of seeding of hPSC derived endothelial cells and pericytes through the on-chip loading ports, together with embedding of a neural organoid in the organoid chamber. Additional illustration of organoid vascularization through vascularization ports emerging from the microfluidic channels (arrowheads). (b) Timeline of neurovascular co-culture. hPSC are used to generate embryoid bodies over 2 days (Day 0-2, Blue), followed by exposure to neural induction media (NI) for 4 days (Day 2-6, Blue). In parallel hPSC are exposed to mesoderm induction media (MIM) (Day 1-4, Red), followed by vascular differentiation media (VD). At day 6, the neural and vascular culture are seeded into the microfluidic chip. Both tissues are cultured in neural differentiation media without vitA (ND-VitA) (Day 6-8, Purple). From day 8 onwards, the media is changed to neural differentiation media containing vitA (ND+VitA). During all steps the media in the organoid chamber is supplemented with 100 ng/mL VEGF165 to facilitate organoid vascularization (Day 8-30, Purple). Media is changed every other day. (c) Brightfield images of the neurovascular coculture from day 8-18. The dashed line indicates the progression of vascular sprouts form the vascularization ports. (d) Immunohistochemistry of a day 30 vascularized brain organoid, stained for CD31 (endothelial cells), PDGFRβ (pericytes) and MAP2 (neurons). Scale bar: 400 µm (c), 200 µm (d).

## Discussion

3D printing of microfluidics promises to enable low cost, high design flexibility, and quick manufacturing and assembly, however, the poor biocompatibility of 3D printed materials remains a major challenge for its use in organ-on-chip applications (Bhattacharjee et al., 2016; Delannoy et al., 2025; Jönsson et al., 2025; Guttridge et al., 2022). In this study, we developed a new biocompatibility assessment pipeline that accounts for cell viability and organoid growth, which both represent essential metrics for assessing the toxicity of materials in 3D organoids and tissues. To reduce resin to resin variability in material toxicity, we implemented a Parylene coating step that is rapid and easy to implement and yields consistent outcomes across different resins, without having to optimize extraction steps on a resin to resin basis.

Our study confirmed the relatively poor biocompatibility of untreated 3D printed materials, as several resins with surgical and dental level biocompatibility certifications show reduced size and increased cell death. Indeed, Dental SG and GR-10 Guide have biocompatibility certifications corresponding to ISO 10993-3 for genotoxicity and ISO 10993-5 for cytotoxicity, while Denta Guide has industry standard cytotoxicity certification according to class I biocompatible materials for dental purposes. Despite the biocompatibility certifications of these three resins, we observed different levels of cell viability and growth after both short and long extraction protocols. This supports the hypothesis that the standard biocompatibility assessment pipelines used in commercial biocompatibility certification are insufficient to assess resin biocompatibility for more complex stem cell derived organoid systems. Resin toxicity primarily stems from leachates of unpolymerized monomers, photoinitiators, and degradation products that diffuse into the culture medium (Bhattacharjee et al., 2016; Delannoy et al., 2025; Jönsson et al., 2025; Guttridge et al., 2022). Previous studies have shown that pre-extracting toxic molecules through extensive washing steps could increase biocompatibility (Jönsson et al., 2025; Musgrove et al., 2023; Salmon et al., 2022). We implemented two extraction protocols and assessed the biocompatibility of four commercially available resins, by measuring cell viability and organoid diameter, the latter being an often overlooked metric in biocompatibility assessment protocols. Evaluating biocompatibility solely based on cell viability suggested that Denta Guide, GR-10, and ABS were all biocompatible. However, when we took organoid size into account, all organoids cultured on materials washed using a shorter protocol had a reduced size, as did those cultured on ABS and Dental SG processed using the long protocol. Therefore, evaluating only cell viability to assess biocompatibility, without a metric for organoid size can overestimate resin biocompatibility, highlighting the need to include organoid size as a metric for assessing biocompatibility of materials for 3D cultures. Although a longer wash protocol renders both the Denta Guide and GR-10 materials biocompatible for cell viability and organoid size, Dental SG and ABS still exhibit significant biocompatibility issues. The variable biocompatibility among resins could be due to several factors, including differences in the general toxicity of leachates, differences in the amount of unpolymerized monomers after curing, and different diffusion rates of toxins out of the material (Rengarajan et al., 2023). Because of these inter-resin differences, extraction protocols need to be reoptimized for each new resin used, which is impractical and time consuming. Therefore, other approaches were explored to identify a single post-processing step that works across all resins. An alternative approach to prevent the leaching of toxins, such as unpolymerized monomers and photoinitiators, into the media is to coat the material with a chemically inert barrier, such as Parylene (Golda-Cepa et al., 2020; Musgrove et al., 2023). Because this approach targets the prevention of diffusion rather than the pre-extraction of leachates, differences in resin composition would be expected to have less effect. Our results indicated that organoids cultured on 3D printed disks coated with Parylene showed similar values for cell viability and organoid diameter to the control. Additionally, variability between different resins was negligible, highlighting the efficiency of Parylene coating as a diffusion barrier. These results indicate that rather than optimizing leachate extraction protocols for each individual resin, Parylene coating may provide a broadly applicable post-processing strategy for organoid biocompatible 3D printed microfluidic fabrication. To validate the effectiveness of Parylene coating on more complex organ on a chip applications, we designed two new microfluidic chips based on a design we previously published for neural organoid and vascular cell co-culture (Salmon et al. 2022). These designs have increased throughput and were designed to fit in a 96 well plate format for ease of handling. After applying Parylene coating to our devices, we measured the contact angle over time, which showed an increase from 72 ° to 85 °, indicating a transition from a moderately hydrophilic to a moderately hydrophobic surface, and consistent with previous Parylene contact angle measurements (Musgrove et al., 2023). Changes in surface chemistry can alter ECM adhesion and functionality, which might in turn alter cell attachment (Llopis-Hernández et al., 2011). We therefore tested the adhesion of endothelial cells and pericytes in the chips, which we confirmed was sufficient to obtain organoid vascularization. Finally, we verified that Parylene coating did not affect cell differentiation by assessing long-term culture of a neural organoid/vascular cell co-culture. Both neural, endothelial, and pericyte fates were maintained over 30 days in culture (of which 24 days were on-chip), and successful vascular sprouting from the microfluidic channels was observed, supporting the biocompatibility of our Parylene coated microfluidic chips. These results indicate that Parylene coating is an effective method to increase the biocompatibility of 3D printed microfluidic chips without affecting cell-material adhesion or the acquisition of neural and formation of endothelial cell pericyte morphology . Together, these findings highlight Parylene coating as a versatile strategy to increase material biocompatibility of 3D printed organ-on-chip devices while reducing resin to resin variability. Our results suggest that the use of Parylene coating for microfluidic chips could be a more universal strategy for rendering 3D printed microfluidic chips biocompatible for organ-on-chip applications.

## Material and Methods

### Microfluidic device fabrication

Both microfluidic chips and 13 mm disks for biocompatibility screening were designed in Solid Edge (Siemens Industry Software, Inc.) and exported as .stl files to Asiga Composer (ASIGA). In Asiga Composer, supports were added, and the model was sliced at 25 μm. For the 3D printed material, Dental SG (Formlabs, RS-F2-DGOR-01), Surgical Guide (Formlabs, RS-F2-SGAM-01), ABS (Prusa Research, 4011), GR-10 Guide (Pro3dure, D1000801) and Denta Guide (Asiga, ASI04504) were used. For the high throughput design, eight chips were printed simultaneously, while for the ease of implementation design, four chips were printed simultaneously. 3D printing was performed using the Asiga Max X27 (ASIGA), after which the parts were sonicated for 2 minutes at RT (HBM machines, 01689), and then briefly washed three times with IPA. Microfluidic channels were washed by injecting 99% isopropanol (IPA, Chem-Lab, CL00.0901) with a 20 mL syringe (Fisher Scientific, 15889152). After IPA washing, the prints were dried using compressed air. After drying, coverslips (Word Precision Instruments, 502041) were glued to the bottom of the chip using UV-curable NOA86 (Norland products), which was cured for 1 minute under the Asiga Flash curing station (ASIGA). Afterwards, the devices were cured for 30 minutes on each side using the Asiga Flash curing station (ASIGA), followed by 120 minutes curing at 60 °C using the Form Cure (Formlabs). For the high throughput design the chips were attached to a bottomless 96-well plate (Greiner, 655209) using double-sided tape (Adhesive Research Inc, 90106NB), which was laser-cut (Speedy 100R, Trotec Laser USA) to fit the design.

### Compound extraction

To extract toxic compounds, 3D prints were washed using a short or a long washing protocol. For the short wash protocol, after device fabrication, 3D prints were washed for 24 hours in 99% IPA, followed by a 24 hour wash in MQ. For the long wash protocol, 3D prints were boiled in MQ for 1 hour, followed by a 24 hour wash in 99% IPA, followed by a 6 day MQ wash. All washes for both protocols were performed under magnetic stirring.

### Parylene coating

Parylene coating was performed after the short wash extraction protocol. Prior to Parylene c coating, prints were treated with an oxygen plasma for 3 minutes at an oxygen flow of 200 standard cubic centimeters per minute and were silanized with 0.1 mL Silane (Sigma, 440272). Subsequently, Parylene C was deposited (Plasma Parylene Systems GmbH). Two deposition steps of 40 minutes each containing 2,5 g of Parylene c deposit were performed to achieve a total coating thickness of 2 μm.

### Contact angle measurement

Static contact angle measurements were performed using the sessile drop method with a ThetaFlex (Biolin Scientific). A 5 μL droplet of ultrapure water was deposited onto the sample surface, and images were acquired immediately after droplet placement. Contact angles were calculated by fitting the droplet profile according to the Young–Laplace model. Measurements were conducted at room temperature on at least three independently prepared samples, from different prints.

### Human pluripotent stem cell culture

All experiments were performed using hPSC (Sigma Aldrich IPSC0028). Stem cells were maintained on Matrigel (Discovery Labware, 354277) coated 6 well plates (Corning, 3516) in E8 flex media (Gibco, A2858501). Cells were split with Dispase (Sigma D4693) after reaching 70-80% confluency. After splitting, cells were cultured in E8 flex media supplemented with 10 μM Y-27632 ROCK inhibitor (Hellobio, HB2297) for 24 hours, after which the medium was replaced with E8 Flex media until confluency was reached.

### Neural organoid differentiation

Neural organoids were generated following the protocol developed by Salmon et al. (2022), which was adapted from Lancaster et al. (2014). To generate aggregates, a U bottom 96 well plate (Falcon 351177) was treated with anti-adherence solution (STEMCELL Technologies, 07010) and subsequently washed twice with DMEM-F12 (Gibco, 31330038). A single cell suspension was generated by incubating the hPSC with Accutase (Gibco, A1110501) for 10 minutes at 37 °C. Afterwards, 9000 cells per well were seeded in the U-bottom plate, containing E8 flex supplemented with 10 μM Y-27632 ROCK inhibitor. The cells were centrifuged at 300 RCF for 5 minutes, after which they were left for 48 h to aggregate. On day 2, E8 flex was replaced with neural induction media. Later, at day 6, the organoids were transplanted to the microfluidic chip for vascularization or embedded in growth factor reduced Matrigel (Discovery Labware, 354230) on the 13 mm disks for material toxicity assessment. The devices were then placed in the incubator for 20 minutes for Matrigel gelation. Afterwards, cerebral differentiation media without vitamin A was placed in the devices. On day 8, the media was replaced with cerebral differentiation media with vitamin A, which was changed every two days.

### Material biocompatibility assessment

To assess material biocompatibility, organoids were embedded in GFR Matrigel on a 13 mm 3D printed disk at day 6. Shortly after seeding, disks were flipped over and positioned on a custom 3D printed tool for 10 minutes in the incubator. At day 14, the organoids were imaged using inverted microscopy (Invitrogen, EVOS), and organoid diameter was measured using FIJI (ImageJ). After imaging, the organoids were separated from their disk and turned into a single cell suspension using TrypLE (Gibco, 12605010). The cells were spun down for 5 minutes at 400 RCF and resuspended in FACS buffer consisting of 98% phosphate buffered saline (PBS) (Gibco 10010015) and 2% fetal bovine serum (FBS) (Gibco, 10270106). Two staining solutions were made, one to stain live cells, composed of 4 μM calcein AM (Enzo, ENZ-52002) and one to stain dead cells, composed of 0.2 mM ethidium homodimer 1 (Chemodex, CDX-E0012-M001). 4 μL of the live stain and 8 μL of the dead stain were incubated with each single cell suspension for 15 minutes at RT. Afterwards, the suspension was centrifuged at 400 RCF for 5 minutes and resuspended in 200 μL of FACS buffer. 80 μL of each suspension was analysed with a flow cytometer (BD Accuri C6, BD Bioscience) to measure the percentage of live and dead cells for each sample. All material biocompatibility assessments were done on three independent biological replicates.

### Vascular differentiation

A mixture of endothelial cells and pericytes was generated based on the protocol previously developed by Salmon et al. (2022). On day 0, a single cell suspension of hPSCs was generated by incubating with Accutase for 10 minutes at 37 °C. Afterwards, 420 000 cells were seeded on GFR Matrigel coated 6 well plates in E8 flex supplemented with 10 μM ROCK inhibitor. On day 1, the media was replaced with mesoderm induction media composed of N2B27 supplemented with 12 μM CHIR99021 (Tocris, 4423) and 30 ng/mL BMP4 (Peprotech, 120-05). On day 3, full confluency should be achieved, and each well was turned into a single cell suspension and split 1:5 into freshly GFR Matrigel coated plates containing mesoderm induction media supplemented with 10 μM ROCK inhibitor. At day 4, mesoderm induction media was replaced with vascular differentiation media composed of N2B27 media supplemented with 100 ng/mL VEGF165 (Peprotech, 100-20) and 2 μM Forskolin (STEMCELL Technologies, 100-0249). On day 6, a mixture of endothelial cells and pericytes was acquired and was ready for on-chip seeding.

### Co-culture on-chip

At day 6 of differentiation, the cerebral organoids were removed from their well plate and placed on sterile Parafilm film (Heathrow Scientific, HS234526B). Afterwards, excess media was removed, and the organoids were embedded in 7 μL Matrigel in the inner chamber of the chip. Next, the chips were placed in the incubator for 20 minutes to facilitate gelation. After Matrigel gelation, cerebral differentiation media supplemented with 100 ng/mL VEGFA was placed in the inner chamber to facilitate endothelial cell sprouting. Next, the microfluidic channels were coated with either GFR Matrigel, Gelatin (Sigma Aldrich, G2500) or Fibronectin (Life Technologies, 33016015). After coating, the pre-differentiated endothelial cells and pericytes were turned into a single cell suspension and were seeded into the microfluidic channels at a concentration of 6 million cells/mL. Cerebral differentiation media with vitamin A, supplemented with 100 ng/mL VEGF165, was changed every two days.

### Vascular attachment assessment

To test vascular attachment, endothelial cells and pericytes were turned into a single cell suspension and stained for 30 minutes with 1 μM CellTracker Green CMFDA dye in vascular differentiation medium (Invitrogen, C7025). Afterwards, the single cell suspension was seeded in the microfluidic channels either coated with 1% GFR Matrigel, 0,2% Gelatin, or 5 μg/mL Fibronectin. The channels were imaged 1 hour and 24 hours after seeding, and the percentage of attached cells was calculated with FIJI using thresholding.

### Immunohistochemistry

The organoids were fixed in 4% paraformaldehyde for 1 hour at RT. Afterwards, the samples were washed three times for 15 minutes in PBS, followed by overnight tissue permeabilization and blocking in blocking buffer composed of 3% bovine serum albumin (BSA) (Sigma, A7906) and 0.3% Triton X-100 (AppliChem, A4975) in PBS. The next day primary antibodies, rabbit anti-CD31(R&D Systems, PA516301,1:100), goat anti-PDGFRβ (R&D Systems, AF385, 1:100), and mouse anti-MAP2 (R&D Systems, MAB3418, 1:100), were incubated for three days. Afterwards, the samples were washed with blocking solution four times for 90, after which the samples were incubated overnight at 4 °C. Next the secondary antibodies, donkey Alexa Fluor, 488 (Invitrogen, A11055, 1:500), 555 (Invitrogen, A31570, 1:500), and 647 (Invitrogen, A32795, 1:500) diluted in blocking solution together with DAPI (Sigma Aldrich, D9542, 1:1000) were incubated for three days at 4 °C. Followed by four washes in PBST 0.3% of 90 minutes followed by an overnight wash at 4 °C. The next day, the washing solution was removed, after which the tissue was cleared for one day using RapiClear 1.49 (SUNJin Lab, RC149001). After clearing, the samples were imaged using a confocal microscope (Leica Microsystems, SP8).

### Statistical analysis

Statistical analysis was performed on GraphPad Prism 10 (GraphPad Software, Inc.). To calculate whether there was a significant difference between materials for the normalized cell survival and organoid diameter, a Brown-Forsythe one way ANOVA with a Welch correction was performed. For all other statistical tests, an unpaired two-tailed t-test with a 95% confidence interval was used. P-value < 0.05 (*), p-value <0.01(**) p-value <0.001 (***), p-value<0.0001 (****).

## Acknowledgments

This work was supported by the Research Foundation Flanders (FWO) research grants G086622N and G086622N to A.R., and G0ACA24N, to A.R. and O.K.O), KU Leuven grants (C14/22/108, C32/17/027, IDN/20/007 to A.R.), by the Allen Distinguished Investigator Award, a Paul G. Allen Frontiers Group advised grant of the Paul G. Allen Family Foundation (to A.R.), and grants from São Paulo Research Foundation (FAPESP 2025/25163-7 to L.O.M. and 2024/08593-5 to A.R. and O.K.O).

## Data availability statement

All data supporting this article have been included as part of the figures.

## References

Amoyav, B., Goldstein, Y., Steinberg, E., & Benny, O. (2021). 3D printed microfluidic devices for drug release assays. Pharmaceutics, 13(1), 1–14. 10.3390/pharmaceutics13010013

Berthier, E., Young, E. W. K., & Beebe, D. (2012). Engineers are from PDMS-land, biologists are from polystyrenia. Lab on a Chip, 12(7), 1224–1237. 10.1039/c2lc20982a

Bhatia, S. N., & Ingber, D. E. (2014). Microfluidic organs-on-chips. Nature Biotechnology, 32(8), 760–772. 10.1038/nbt.2989

Bhattacharjee, N., Urrios, A., Kang, S., & Folch, A. (2016). The upcoming 3D-printing revolution in microfluidics. Lab on a Chip, 16(10), 1720–1742. 10.1039/c6lc00163g

Bouchema, T. S. eddine, Saunier, J., Mollier, L., Mauriello, J., Savard, B., & Yagoubi, N. (2026). Comparison of three dental resins for 3D printing of orthodontic appliances: Comparison of leaching, biocompatibility, and thermo-mechanical properties after post-curing and aging. Dental Materials, 42(3), 381–402. 10.1016/j.dental.2025.10.013

Delannoy, E., Burette, A., Janel, S., Poiret, S., Deboosere, N., Daniel, C., & Grassart, A. (2025). Gut-on-chip methodology based on 3D-printed molds: a cost-effective and accessible approach. Lab on a Chip, 25(17), 4396–4409. 10.1039/d5lc00147a

Golda-Cepa, M., Engvall, K., Hakkarainen, M., & Kotarba, A. (2020). Recent progress on parylene C polymer for biomedical applications: A review. Progress in Organic Coatings, 140(November 2019), 105493. 10.1016/j.porgcoat.2019.105493

Guttridge, C., Shannon, A., O’Sullivan, A., O’Sullivan, K. J., & O’Sullivan, L. W. (2022). Biocompatible 3D printing resins for medical applications: A review of marketed intended use, biocompatibility certification, and post-processing guidance. Annals of 3D Printed Medicine, 5, 100044. 10.1016/j.stlm.2021.100044

Jönsson, A., Iatrou, A., Wildfang, L., Neumann, D. J., Gürbüz, H., Schoenmaker, C. A. A., Dalgaard, M. D., Jensen, P. R., & Dufva, M. (2025). Enhanced biocompatibility of 3D printed resin parts via wet autoclave postprocessing: implications for stem cell organ-on-a-chip culture. Materials Advances, 6(7), 2180–2191. 10.1039/d4ma01191k

Kamata, S., Hashiyama, R., Hana-ika, H., Ohkubo, I., Saito, R., Honda, A., Anan, Y., Akahoshi, N., Noguchi, K., Kanda, Y., & Ishii, I. (2020). Cytotoxicity comparison of 35 developmental neurotoxicants in human induced pluripotent stem cells (iPSC), iPSC-derived neural progenitor cells, and transformed cell lines. Toxicology in Vitro, 69(September), 104999. 10.1016/j.tiv.2020.104999

Kim, I. Y., Kwak, M., Kim, J., Lee, T. G., & Heo, M. B. (2022). Comparative Study on Nanotoxicity in Human Primary and Cancer Cells. Nanomaterials, 12(6). 10.3390/nano12060993

Llopis-Hernández, V., Rico, P., Ballester-Beltrán, J., Moratal, D., & Salmerón-Sánchez, M. (2011). Role of surface chemistry in protein remodeling at the cell-material interface. PLoS ONE, 6(5). 10.1371/journal.pone.0019610

Louis Jun Ye Ong,* Surasak Kasetsirikul, Laura A. Milton, Xiaolei Nie, Andrea W. Eiken, James Chirnside, Lucy-May Gillian Young, Gregory P. Nordin, and Y.-C. T. (2025). 3D-Printed Unibody Microfluidic Devices for Organ-on-Chip Applications. Advanced Material Technologies, 10(e01056).

Macdonald, N. P., Cabot, J. M., Smejkal, P., Guijt, R. M., Paull, B., & Breadmore, M. C. (2017). Comparing Microfluidic Performance of Three-Dimensional (3D) Printing Platforms. Analytical Chemistry, 89(7), 3858–3866. 10.1021/acs.analchem.7b00136

Musgrove, H. B., Cook, S. R., & Pompano, R. R. (2023). Parylene-C Coating Protects Resin-3D-Printed Devices from Material Erosion and Prevents Cytotoxicity toward Primary Cells. ACS Applied Bio Materials, 6(8), 3079–3083. 10.1021/acsabm.3c00444

Nianzhen Li, Schwartz, M., & Ionescu-Zanetti, C. (2009). PDMS compound adsorption in context. Journal of Biomolecular Screening, 14(2), 194–202. 10.1177/1087057108327326

O’Grady, B. J., Geuy, M. D., Kim, H., Balotin, K. M., Allchin, E. R., Florian, D. C., Bute, N. N., Scott, T. E., Lowen, G. B., Fricker, C. M., Fitzgerald, M. L., Guelcher, S. A., Wikswo, J. P., Bellan, L. M., & Lippmann, E. S. (2021). Rapid prototyping of cell culture microdevices using parylene-coated 3D prints. Lab on a Chip, 21(24), 4814–4822. 10.1039/d1lc00744k

Rengarajan, V., Clyde, A., Pontsler, J., Valiente, J., Peel, A., & Huang, Y. (2023). Assessing Leachable Cytotoxicity of 3D-Printed Polymers and Facile Detoxification Methods. *3D Printing and Additive Manufacturing*, *10*(5), 1110–1121. 10.1089/3dp.2021.0216

Riester, O., Laufer, S., & Deigner, H. P. (2022). Direct 3D printed biocompatible microfluidics: assessment of human mesenchymal stem cell differentiation and cytotoxic drug screening in a dynamic culture system. Journal of Nanobiotechnology, 20(1), 1–18. 10.1186/s12951-022-01737-7

Rogers, H. B., Zhou, L. T., Kusuhara, A., Zaniker, E., Shafaie, S., Owen, B. C., Duncan, F. E., & Woodruff, T. K. (2021). Dental resins used in 3D printing technologies release ovo-toxic leachates. Chemosphere, 270, 129003. 10.1016/j.chemosphere.2020.129003

Salmon, I., Grebenyuk, S., Abdel Fattah, A. R., Rustandi, G., Pilkington, T., Verfaillie, C., & Ranga, A. (2022). Engineering neurovascular organoids with 3D printed microfluidic chips. Lab on a Chip, 22(8), 1615–1629. 10.1039/d1lc00535a

Steinberg, E., Friedman, R., Goldstein, Y., Friedman, N., Beharier, O., Demma, J. A., Zamir, G., Hubert, A., & Benny, O. (2023). A fully 3D-printed versatile tumor-on-a-chip allows multi-drug screening and correlation with clinical outcomes for personalized medicine. Communications Biology, 6(1), 1–14. 10.1038/s42003-023-05531-5

van Meer, B. J., de Vries, H., Firth, K. S. A., van Weerd, J., Tertoolen, L. G. J., Karperien, H. B. J., Jonkheijm, P., Denning, C., IJzerman, A. P., & Mummery, C. L. (2017). Small molecule absorption by PDMS in the context of drug response bioassays. Biochemical and Biophysical Research Communications, 482(2), 323–328. 10.1016/j.bbrc.2016.11.062

Zhang, C., Yu, Z., Tang, H., Tian, K., Jiang, M., Li, Z., & Xu, D. (2026). A 3D-printed multi-channel microfluidic device for precise dissolved oxygen regulation in cancer hypoxia research. Talanta, 296(June 2025), 128469. 10.1016/j.talanta.2025.128469

Zhu, F., Friedrich, T., Nugegoda, D., Kaslin, J., & Wlodkowic, D. (2015). Assessment of the biocompatibility of three-dimensional-printed polymers using multispecies toxicity tests. Biomicrofluidics, 9(6), 1–5. 10.1063/1.4939031

